# Endothelial chemokine decoy ACKR1 mitigates no-reflow by suppressing inflammatory microthrombosis in ischemic stroke

**DOI:** 10.64898/2026.12.07.772119

**Authors:** Mengyuan Guo, Haoyi Fang, Siyan Tang, Huaijun Chen, Zhengming Tian, Weilin Liu, Yucheng Li, Ye Lyu, Zihan Li, Yakun Gu, Rong Du, Qianqian Shao, Zirui Xu, Feiyang Jin, Xiaoxiao Ge, Xiuhai Guo, Xunming Ji, Jia Liu

**Affiliations:** Beijing Institute of Brain Disorders, Laboratory of Brain Disorders, Hypoxia Conditioning Translational Laboratory of Clinical Medicine, Chinese Institutes for Medical Research, Ministry of Science and Technology, Collaborative Innovation Center for Brain Disorders, Capital Medical University, Beijing, China; Department of Neurology, Xuanwu Hospital, Capital Medical University, Beijing, China; Department of Neurosurgery, Xuanwu Hospital, Capital Medical University, Beijing, China; Department of Neurosurgery, Second Affiliated Hospital, School of Medicine, Zhejiang University, Jiefang Road 88th, Hangzhou 310016, China; Zhejiang Key Laboratory of Research and Transformation for Major Neurosurgical Diseases, Hangzhou, China

**Keywords:** ischemic stroke, ACKR1, cerebral blood flow, microthrombosis, endothelial inflammation

## Abstract

**Background:** The no-reflow phenomenon following macrovascular recanalization therapies for ischemic stroke predicts poor clinical prognosis. Endothelial activation and immunothrombosis may contribute to this process, yet their temporal cascade and key endothelial regulators remain incompletely defined. Atypical Chemokine Receptors (ACKRs) are decoy receptors that bind pro-inflammatory chemokines and resolve inflammation, but their roles in stroke-related no-reflow remain unclear.

**Methods:** We investigated the temporal dynamics of post-reperfusion microthrombosis in a transient middle cerebral artery occlusion (tMCAO) mouse model. Single-cell RNA sequencing was used to identify candidate endothelial regulators. ACKR1 function was evaluated using inducible endothelial-specific knockout mice (*Ackr1*^flox/flox; Cdh5-CreERT2⁺) and brain endothelium-specific AAV-mediated overexpression (AAV-Ackr1 X1.1). We developed and evaluated a cell-permeable ACKR1-mimicking peptide (TAT-ACKR1 ④) after stroke. Outcome assessment included neurological outcomes, such as sensorimotor and cognitive performance, infarct volume, cerebral perfusion, microthrombi formation, and endothelial inflammation.

**Results:** Endothelial inflammatory activation preceded platelet–fibrin–predominant microthrombus formation. Single-cell RNA sequencing revealed selective upregulation of *Ackr1*, but not *Ackr2–4*, in inflammatory endothelial subsets after cerebral ischemia. Endothelial-specific ACKR1 knockout exacerbated endothelial activation, microthrombosis, and ischemic injury, supporting an endogenous protective role. AAV X1.1-mediated endothelium-specific overexpression increased the proportion of ACKR1-expressing cerebral capillary endothelial cells from approximately 7% to 46%, improved cerebral reperfusion, reduced infarct volume, and conferred sustained neurological benefits for up to 28 days. Mechanistically, endothelial ACKR1 suppressed immunothrombosis through two pathways: reducing endothelial expression of prothrombotic molecules (VCAM-1, ICAM-1, and vWF) and increasing expression of the profibrinolytic tissue plasminogen activator (tPA). Reestablishing thrombotic balance disrupted the endothelial inflammation–immunothrombosis cascade and restored effective microcirculatory reperfusion despite macrovascular recanalization. Post-stroke administration of TAT-ACKR1④ recapitulated these protective effects, reducing microthrombosis, improving microvascular reperfusion, and attenuating ischemia/reperfusion brain injury.

**Conclusions:** Endothelial ACKR1 alleviates no-reflow by suppressing immunothrombosis and restoring microcirculatory perfusion, representing a potential therapeutic target to promote stroke recovery in conjunction with recanalization therapies.

**Clinical Perspective:** *What Is New?:*

- Endothelial inflammatory activation precedes microthrombus formation after cerebral reperfusion, identifying an early potential intervention point in the development of no-reflow.
- Inducible endothelial-specific *Ackr1* deletion exacerbates endothelial activation, microthrombosis, and ischemic injury, identifying endogenous endothelial ACKR1 as a protective regulator of the inflammatory and thrombotic processes underlying no-reflow.
- Endothelial ACKR1 overexpression suppresses inflammatory and prothrombotic signaling, restores tissue plasminogen activator expression, and improves microvascular perfusion, while an ACKR1-mimetic peptide reproduces these protective effects in experimental stroke.

*What Are the Clinical Implications?:*

- Persistent microvascular obstruction after large-vessel recanalization represents a potential therapeutic target for improving tissue reperfusion and recovery after ischemic stroke.
- Targeting endothelial ACKR1 may help alleviate no-reflow by limiting inflammation-driven microthrombus formation and restoring the balance between thrombosis and fibrinolysis.
- The benefits of an ACKR1-mimetic peptide on microvascular reperfusion and brain injury support further translational evaluation as an adjunct to recanalization therapies, although efficacy and safety in patients remain to be established.

## Introduction

Ischemic stroke is a leading cause of mortality and long-term disability across the world^1–4^. Although endovascular thrombectomy and thrombolysis achieve macrovascular recanalization^5^, penumbral post-reperfusion hypoperfusion, known as the “no-reflow”^6,7^ phenomenon, remains a major cause of poor clinical outcomes^8,9^. Restoring microvascular perfusion remains a significant challenge to neurorecovery, as no existing treatments target ischemia-induced microcirculatory dysfunction. This therapeutic gap underscores the critical importance of identifying and characterizing novel regulators of microcirculatory homeostasis^10^.

The “no-reflow” phenomenon is partly driven by a feedforward loop of endothelial cell (EC) activation, inflammatory cell recruitment, and microthrombosis^11–13^. Cerebral ischemia elevates brain tissue chemokines (e.g., CCL2, CXCL2)^14^ that trigger EC inflammation, thereby upregulating adhesion molecules (e.g., VCAM-1, ICAM-1), promoting leukocyte adhesion^15^ and platelet aggregation^16^. These processes ultimately lead to microvascular obstruction and impaired perfusion. Atypical chemokine receptors (ACKRs) act as “chemokine sinks” that bind, internalize, and degrade chemokines without canonical signaling, thereby limiting vascular inflammation^17–19^. ACKRs are implicated in multiple diseases^20,21^, but their role in stroke and no-reflow remains undefined. We hypothesized that an EC-specific ACKR subtype may regulate chemokine-driven microvascular dysfunction in ischemic stroke.

Here, we delineate the temporal cascade and compositional features of post-stroke microthrombosis and identify endothelial activation as an early upstream event. Based on single-cell RNA sequencing (scRNA-seq) and biological validation, we show that ACKR1 is selectively upregulated in penumbral inflammatory ECs after experimental stroke. Endothelial-specific knockout of ACKR1 exacerbates endothelial activation and platelet-fibrin-related microthrombosis, confirming an endogenous regulatory role for endothelial ACKR1 in microvascular injury following reperfusion. Consistently, endothelial-specific ACKR1 overexpression suppressed endothelial inflammation, inhibited prothrombotic signaling, and enhanced thrombolytic activity, thereby reducing microthrombosis and restoring microcirculatory perfusion, and ultimately alleviating ischemic brain injury. Translationally, a TAT-conjugated ACKR1-mimetic peptide recapitulated these in vivo protective effects. Our findings identify ACKR1 as a critical regulator of microvascular homeostasis and a promising therapeutic target for the no-reflow phenomenon.

## Methods

Detailed experimental methods, statistical analyses, and additional antibody information are available in the Supplementary Materials.

### Experimental Animals and tMCAO Model

All animal experiments were approved by the Animal Welfare and Ethics Committee of Capital Medical University (permit no. AEEI-2021-058). Male C57BL/6J mice were purchased from SPF (Beijing) Biotechnology Co., Ltd. and housed under SPF conditions. Ackr1-floxed mice were crossed with Cdh5-Cre mice to generate endothelial conditional knockout mice (ACKR1 iECKO; Ackr1^flox/flox^; Cdh5-Cre⁺). Cre-negative Ackr1^flox/flox^ littermates served as controls (Flox-Con). Both genotypes received the same tamoxifen treatment regimen.

For AAV-mediated Ackr1 overexpression, 4-week-old mice received bilateral intracerebroventricular injections of AAV-X1.1 encoding Ackr1 or empty control vector (5 μL, 1×10¹³ vg/mL) using a 10 μL Hamilton syringe (1701N, part no. 80000) at coordinates (AP –0.5 mm, ML ±1.0 mm, DV –2.0 mm). After 3–4 weeks, mice were subjected to transient middle cerebral artery occlusion (tMCAO) or sham surgery as described previously^22^. Briefly, anesthesia was induced with isoflurane (RWD, R583S; 3%– 4% induction, 1.5%–2% maintenance). A 6-0 silicone-coated nylon suture (diameter 0.20 ± 0.02 mm, coated length 5–6 mm) was introduced via the external carotid artery to occlude the middle cerebral artery for 90 minutes. Cerebral blood flow was monitored by laser Doppler flowmetry to confirm occlusion (≤30% of baseline) and reperfusion. Sham-operated mice underwent the same procedure without filament insertion. Animals that died or did not achieve the predefined CBF reduction were excluded. Surgeons and outcome assessors were blinded to group allocation.

### Assessment of Cerebral Blood Perfusion

Laser speckle contrast imaging (RFLSI Ⅲ, RWD) was performed before modeling, after occlusion, and 10 minutes after reperfusion to evaluate superficial cerebral blood perfusion. Arterial spin labeling (ASL) perfusion imaging was performed 24 hours after reperfusion to assess cerebral hemodynamic changes. For both modalities, the ischemic core was defined as areas with perfusion <30% of baseline, and the penumbra as areas with 30–50% of baseline. Quantitative analyses of infarct core, penumbra, and regional CBF in cortex, hippocampus, striatum, and thalamus were performed by a blinded researcher using Python scripts and 3D Slicer software.

### Assessment of Cerebral Microthrombi

Immunofluorescence staining was performed to evaluate fibrinogen-rich and platelet-associated microthrombi at 3, 6, and 24 h, and NETs-containing immunothrombi (24 h and 3 d) after tMCAO. Coronal brain sections (40–60 μm) were stained with anti-fibrinogen antibody (Abcam, ab34269; 1:100), anti-CD41 recombinant monoclonal antibody (Proteintech, 87395-1-RR; 1:500), anti-Ly6g (Servicebio, GB12229; 1:500), anti-citrullinated histone H3 (Abcam, ab5103; 1:500), and fluorescein-labeled lectin (Vector Labs, DL-1178-1; 1:300), followed by DAPI counterstaining. Microthrombi were quantified as fibrinogen⁺ or CD41⁺ coverage of lectin⁺ area (%) or as the microthrombus index (fibrinogen⁺lectin⁺DAPI⁺ vessels/total lectin⁺DAPI⁺ vessels, normalized to sham), as indicated. The microthrombus index was calculated as the ratio of fibrinogen⁺lectin⁺DAPI⁺ vessels to total lectin⁺DAPI⁺ vessels, normalized to sham. NETs-positive microthrombi were identified as Ly6G⁺H3Cit⁺lectin⁺DAPI⁺ structures.

### Assessment of Vascular Recanalization Ratio

Vascular recanalization was quantified using a dual-lectin method as described previously. Mice received intravenous DyLight 647-conjugated lectin (Vector Labs, DL-1178; 200 μL, 1:100, 10 μg/mL) 15 min before euthanasia to label recanalized vessels. Brain sections (40 μm) were stained with DyLight 488-conjugated lectin to label the total vascular bed. Confocal images (LSM880, Carl Zeiss) were analyzed using ImageJ to calculate the recanalization ratio: (Lectin-647⁺ vessels / Lectin-488⁺ vessels) × 100.

### Assessment of Thrombosis-Related Molecule Expression

Immunofluorescence staining was performed at 3, 6, and 24 h after tMCAO for ICAM-1 (Invitrogen, MA5407; 1:200), VCAM-1 (Abcam, ab134047; 1:100), vWF (Abcam, ab11713; 1:100), and at 24h for tPA (Bioss, bs-1545R; 1:100) expression on cerebral vasculature, co-stained with fluorescein-labeled lectin (1:300) and DAPI. Vascular marker expression was quantified as the percentage of lectin⁺ area positive for each marker or as the immunopositive vessel index (marker⁺lectin⁺DAPI⁺ vessels/total lectin⁺DAPI⁺ vessels, normalized to sham), as indicated. Total tPA protein levels in ischemic brain tissue were measured by ELISA (ELK Biotechnology, ELK2570). To investigate transcriptional regulation, bEnd.3 cells were subjected to oxygen-glucose deprivation (OGD)^23^ for 12 h, and ICAM-1 and vWF mRNA levels were quantified by qPCR (primers in Supplementary Table S4). To investigate the role of endogenous tPA, PAI-1 (MCE, HY-P71133; 0.5 μg/μL) or PBS was administered intracerebroventricularly at 6 h after reperfusion^24^.

### Assessment of Neurological Outcomes

Neurological function was assessed as described previously^25–27^ at baseline and at 24 h, 7 d, 14 d, 21 d, and 28 d after tMCAO. The modified Garcia score (0–15) was used to evaluate overall neurological function. Sensorimotor function was assessed by the adhesive removal test, motor coordination by the grid walking test, and spontaneous activity by the open field test. Cognitive function was evaluated at 28 d using the Y-maze and novel object recognition tests. Survival was monitored daily, and Kaplan-Meier curves were compared by log-rank test. T2-weighted MRI was performed at 24 h and 28 d to quantify infarct volume, brain edema, and atrophy using ITK-SNAP and ImageJ by a blinded observer.

### ACKR1-Mimetic Peptides and Functional Validation

Eight ACKR1-mimetic peptides were synthesized (Sangon Biotech) and purified by HPLC to ≥98% purity (sequences in Supplementary Table S3). Binding to CCL2 and CXCL2 was predicted by AlphaFold3^28^ and validated by microscale thermophoresis (MST)^29^, identifying peptide ④ as the most potent binder. Peptide ④ attenuated chemokine-induced inflammation in cell-based assays. For in vivo delivery, peptide ④ was fused to the HIV-1 TAT domain^30^ to generate TAT-④ (sequence: YGRKKRRQRRRVRSKTVLLYTCQSQKILDAMLN), administered via tail vein (10 mg/kg; 330 μL per injection) immediately, 6 h, and 12 h after reperfusion. A TAT-conjugated scrambled peptide (TAT-④-Scr, sequence: YGRKKRRQRRRRVSLKVTLYLTIQASMQCLKDN) served as the negative control and was administered using the same dose, injection volume, route, and schedule.

### Statistical Analysis

Data are presented as means ± SD. Normality was assessed by Shapiro-Wilk test. Comparisons between two groups used unpaired t-test or Mann-Whitney U test. Multiple comparisons were performed by one-way or two-way ANOVA followed by Tukey’s post hoc test. Pearson or Spearman correlation was used as appropriate. P < 0.05 was considered statistically significant. Analyses were conducted using GraphPad Prism 10. Detailed statistics for each figure are provided in Table S5.

## Results

### Temporal dynamics and composition of microthrombi after acute cerebral ischemia

To characterize the dynamic features of post-reperfusion no-reflow, we established a transient middle cerebral artery occlusion (tMCAO) mouse model, used laser speckle contrast imaging (LSCI) for quality control of cerebral blood flow (CBF), and assessed microcirculatory perfusion, microthrombus composition, and endothelial inflammatory activation at serial time points after reperfusion (Figure 1A). At 24 h post-reperfusion, dual lectin labeling (intravascular Lectin 647 for perfused vessels and post-fixation Lectin 488 for total microvessels) revealed a marked reduction in the vascular reflow index in the mouse brain after tMCAO, indicating pronounced microcirculatory hypoperfusion (Figure 1B). We next measured the composition of microthrombi in penumbral microvessels. CD41⁺ platelet coverage was significantly increased in tMCAO mice compared with sham controls (Figure 1C). Fibrin(ogen)^+^ (a marker of microthrombi^31^) microthrombi were abundant in penumbral microvessels (Figure 1D). Circulating immune cells (especially neutrophils) recruited to the ischemic brain are also involved in microthrombus formation, known as immunothrombosis^32^, with neutrophil extracellular traps (NETs) as key contributors^33^. However, NET-related microthrombi (Ly6G⁺H3Cit⁺) were minimal at 24 h and did not increase significantly relative to sham (Figure 1E). These data indicate that platelet-fibrin microthrombi are the dominant subtype at this acute post-stroke stage.

**Figure 1.**
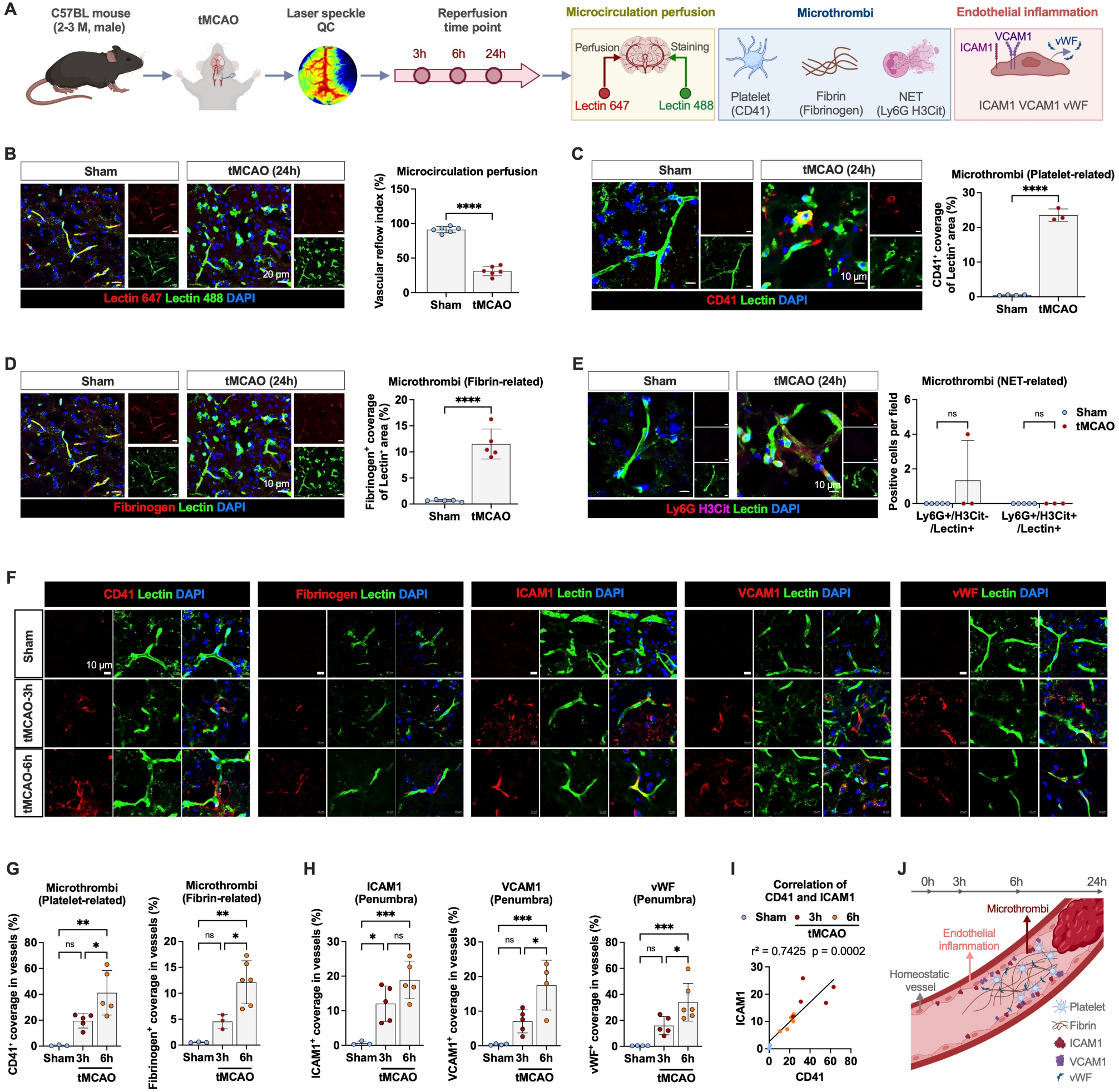
Microvascular reperfusion impairment is accompanied by microthrombosis and endothelial inflammation after tMCAO. (A) Experimental workflow in 2 – 3-month-old male C57BL/6 mice subjected to tMCAO, with laser speckle contrast imaging for model quality control and assessments at 3, 6, and 24 h after reperfusion. (B) Representative dual-lectin fluorescence images and quantification of the vascular reflow index in Sham and tMCAO mice at 24 h after surgery. Lectin-647, red; lectin-488, green; DAPI, blue. (C) Representative CD41/lectin immunofluorescence images and quantification of platelet-associated microthrombi in the ischemic penumbra of Sham and tMCAO mice at 24 h after surgery. (D) Representative fibrinogen/lectin immunofluorescence images and quantification of fibrinogen-associated microthrombi in the same groups and region at 24 h after surgery. (E) Representative Ly6G (red), H3Cit (magenta), and lectin (green) immunofluorescence images and quantification of positive cells in the ischemic penumbra of Sham and tMCAO mice at 24 h after surgery. (F) Representative immunofluorescence images of CD41, fibrinogen, ICAM1, VCAM1, and vWF in the ischemic penumbra of Sham mice and mice at 3 and 6 h after tMCAO reperfusion. (G, H) Quantification of CD41 and fibrinogen coverage (G) and ICAM1, VCAM1, and vWF coverage (H) of lectin⁺ area. (I) Linear regression analysis between CD41 and ICAM1 vascular coverage across Sham, tMCAO-3 h, and tMCAO-6 h groups (r²=0.7425; P=0.0002). (J) Schematic illustrating endothelial inflammation, platelet and fibrinogen deposition, and microcirculatory impairment during the first 24 h after tMCAO. Data are mean ± SD (n=3–6). Statistical analysis: t-test, or one-way or two-way ANOVA followed by Tukey’s multiple comparisons test. *P<0.05, **P<0.01, ***P<0.001, ****P<0.0001. Scale bars, 20 μm in B and 10 μm in C–F.

Platelet adhesion and fibrin deposition are both highly dependent on endothelial activation. To define the temporal dynamics of endothelial activation and microthrombus formation, we examined endothelial adhesion molecules (intercellular adhesion molecule-1, ICAM1; vascular cell adhesion molecule-1, VCAM1), von Willebrand factor (vWF, a key mediator of fibrin-related thrombosis), and microthrombus formation at earlier time points (3 h and 6 h) after reperfusion. ICAM-1 expression on penumbral endothelium was already significantly elevated at 3 h, while VCAM-1 and vWF showed an upward trend without statistical significance (Figure 1F, H). However, CD41^+^ platelet coverage and fibrin(ogen)^+^ microthrombi did not reach statistical significance until 6 h after reperfusion (Figure 1F, G). Correlation analysis confirmed a strong positive association between endothelial ICAM-1 expression and platelet vascular coverage across time points (Figure 1I), suggesting endothelial inflammatory activation serves as an early event in microthrombus formation and microcirculatory perfusion.

Collectively, these data reveal that endothelial inflammatory activation precedes overt microthrombosis post-reperfusion and that fibrin-related microthrombi constitute the major occlusive component of the microvasculature in the acute phase (Figure 1J).

### Endogenous ACKR1 is selectively upregulated in inflammatory endothelial subsets after cerebral ischemia

Given that endothelial inflammation is an early event in microthrombosis, we next sought to identify endothelial regulators that modulate this pathological cascade. We first performed scRNA-seq to characterize EC responses to cerebral ischemia (Figure 2A). Transcriptomic analysis identified numerous differentially expressed genes (DEGs) in ECs 3 days post-tMCAO, with marked upregulation of pro-inflammatory genes (Figure 2B). GO enrichment of upregulated DEGs demonstrated enrichment of pro-inflammatory pathways, including innate immune response, leukocyte adhesion, and granulocyte chemotaxis, indicating ECs as key inflammatory amplifiers following cerebral ischemia (Figure 2C). Further, ischemia specifically increased the EC3 subtype, which highly expressed pro-inflammatory genes and adhesion factors, including *Lrg1*, *Icam1*, *Vcam1*, *Sele*, *Selp*, and *Spp1* (Figure 2D-E), key mediators of microthrombosis formation.

**Figure 2.**
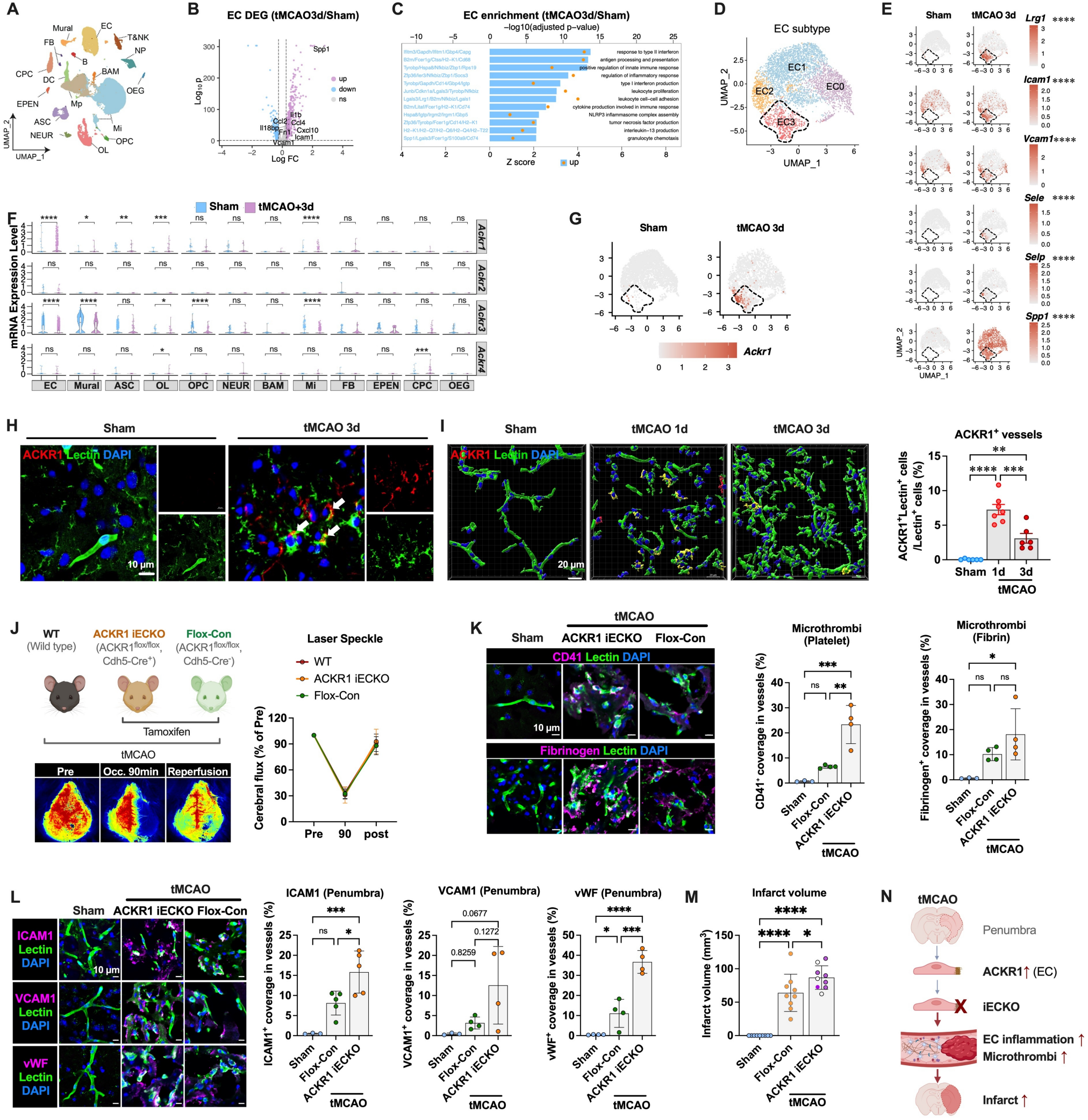
Endothelial ACKR1 is upregulated after ischemic stroke, and its deletion exacerbates endothelial inflammation and microthrombosis. (A) UMAP visualization of 17 transcriptionally distinct cell clusters identified by single-cell RNA sequencing of ipsilateral brain tissue collected at 3 and 14 days after tMCAO or sham surgery. (B) Volcano plot of differentially expressed genes in endothelial cells (ECs) at 3 days after tMCAO versus Sham. (C) Gene Ontology enrichment analysis of inflammatory pathways in ECs at 3 days after tMCAO versus Sham. (D) UMAP visualization of four endothelial subpopulations (EC0–EC3). (E) UMAP feature plots of adhesion-related molecules in Sham and 3-day post-tMCAO groups. (F) Violin plots showing *Ackr1*, *Ackr2*, *Ackr3*, and *Ackr4* expression across the 17 cell clusters. (G) UMAP feature plots of ACKR1 expression in Sham and 3-day post-tMCAO groups. (H) Representative ACKR1/lectin/DAPI immunofluorescence images from Sham and 3-day post-tMCAO mice. White arrows indicate ACKR1⁺lectin⁺ cells. (I) Time-course quantification of ACKR1⁺lectin⁺ cells as a percentage of total lectin⁺ cells. (J) Experimental design showing tamoxifen induction in ACKR1 iECKO and Flox-Con mice, followed by tMCAO in WT, ACKR1 iECKO, and Flox-Con mice. Representative laser speckle contrast images and relative cerebral blood flow at baseline, 90 min of occlusion, and reperfusion assess model comparability across groups. (K) Representative CD41 and fibrinogen immunofluorescence images and quantification of their coverage of lectin⁺ vascular area in Sham, tMCAO+Flox-Con, and tMCAO+ACKR1 iECKO groups at 24 h after surgery. (L) Representative ICAM1, VCAM1, and vWF immunofluorescence images and quantification of their coverage of lectin⁺ vascular area in the same groups at 24 h after surgery. In K and L, target markers are magenta, lectin is green, and DAPI is blue. (M) Quantification of infarct volume in Sham, tMCAO+Flox-Con, and tMCAO+ACKR1 iECKO groups at 24 h after surgery. (N) Schematic summarizing ACKR1 upregulation in the ischemic penumbra and the exacerbation of endothelial inflammation, microthrombosis, and infarct following endothelial ACKR1 deletion. Data are mean ± SD (n=3–7). Statistical analysis: one-way ANOVA, followed by Tukey’s multiple comparisons test. *P<0.05, **P<0.01, ***P<0.001, ****P<0.0001. Scale bars, 10 μm in H, K, and L; 20 μm in I. ASC, astrocyte; B, B cell; BAM, boundary-associated macrophage; CPC, choroid plexus epithelial cell; DC, dendritic cell; EC, endothelial cell; EPEN, ependymal cell; FB, fibroblast-like cell; Mp, macrophage; Mi, microglia; Mural, mural cells; NEUR, neuron; NP, neutrophil; OEG, olfactory ensheathing glial cell; OL, oligodendrocyte; OPC, oligodendrocyte precursor cell; T&NK, T cells and natural killer cells.

To identify targets to counteract endothelial inflammation, we profiled *Ackr1-4* expression. ACKRs act as natural chemokine scavengers and are critical mediators of chemokine-driven inflammation. *Ackr1* was significantly upregulated post-ischemia, most prominently in ECs, whereas *Ackr2* and *Ackr4* were nearly undetectable. *Ackr3* showed no significant upregulation and was downregulated in some cell types after ischemia (Figure 2F). *Ackr1* was specifically elevated in the inflammatory EC3 subtype (Figure 2G), suggesting a functional link to EC inflammation and immunothrombosis. Next, we validated ACKR1 expression post-stroke. Immunofluorescence staining confirmed that ACKR1 co-localized specifically with the vascular marker Lectin in the ischemic penumbra of mice 3 days post-tMCAO, consistent with scRNA-seq results (Figure 2H). Temporal analysis showed ACKR1^+^ ECs peaked at 1 d post-ischemia (7.26% of ECs) and declined by 3 days (3.1% of ECs) (Figure 2I), aligning with acute-phase chemokine elevation in stroke.

These data indicate that ACKR1 is selectively induced in cerebral inflammatory ECs after reperfusion, prompting us to further define its functional role.

### Cerebral endothelial-specific ACKR1 deletion exacerbates post-stroke endothelial inflammation, microthrombosis, and ischemic brain injury

To investigate the functional role of endothelial ACKR1 on cerebral microcirculation post-stroke, we generated tamoxifen-inducible endothelial-specific ACKR1 knockout mice (ACKR1 iECKO) by crossing ACKR1^flox/flox^ mice with Cdh5-CreERT2 mice. ACKR1^flox/flox^ with Cdh5-CreERT2^−/−^ littermates served as flox controls (Flox-Con). LSCI confirmed comparable CBF reduction during ischemia and reperfusion across groups (Figure 2J), indicating consistent ischemic insult between genotypes.

At the cerebral microvascular level, ACKR1 iECKO mice exhibited significantly increased CD41^+^ platelet coverage and fibrin(ogen)^+^ microthrombi in penumbral microvessels compared with Flox-Con controls at 24 h after reperfusion (Figure 2K). Endothelial deletion of ACKR1 also markedly augmented the ischemia-induced upregulation of vascular ICAM-1 and vWF, while VCAM-1 showed an increasing trend that did not reach statistical significance (Figure 2L). Body weight loss after tMCAO was comparable in ACKR1 iECKO and Flox-Con mice (Figure S1A). Neurological function assessments revealed that ACKR1 iECKO mice exhibited lower modified Garcia scores, longer touch latency in the adhesive removal test, and higher forelimb fault rates in the grid-walking test than Flox-Con mice after tMCAO (Figure S1B-C), suggesting endothelial ACKR1 deletion aggravated post-stroke neurological deficits. At the tissue level, endothelial ACKR1 deletion also resulted in larger cerebral infarct volumes on T2-weighted MRI at 24 h post-stroke, whereas brain edema did not differ significantly between ACKR1 iECKO and Flox-Con mice (Figure 2M, S1E-F).

Together, these data demonstrate that endothelial ACKR1 functions as an endogenous suppressor of endothelial inflammation and platelet-fibrin microthrombosis after reperfusion, and that its deletion exacerbates microvascular pathology and ischemic brain injury (Figure 2N).

### Endothelial-specific ACKR1 overexpression suppresses endothelial inflammation-driven prothrombotic pathways and reduces microthrombosis by decreasing adhesion molecule/vWF expression

Given that endogenous ACKR1 exerts protective but limited effects, we next investigated whether enhancing endothelial ACKR1 expression could confer robust protection against microthrombosis and no-reflow. We constructed a cerebral EC-specific ACKR1 overexpression system using AAV X1.1, a cerebral EC-specific serotype^34^. Before inducing tMCAO, we delivered this AAV into the mouse brain via stereotaxic infusion (Figure 3A). Immunofluorescence confirmed substantially increased ACKR1^+^ ECs on the ischemic side of tMCAO mice (Figure 3B) and specifically on ECs rather than in neurons, microglia/myeloid cells, or astrocytes (Figure S2). Co-expression of Flag/EGFP (an exogenous tag), ACKR1, and EC marker CD31 showed that exogenous ACKR1^+^ ECs (Flag/EGFP^+^) accounted for approximately 46.6% of the ECs (Figure 3C), confirming effective and specific EC-targeted ACKR1 overexpression for functional validation.

**Figure 3.**
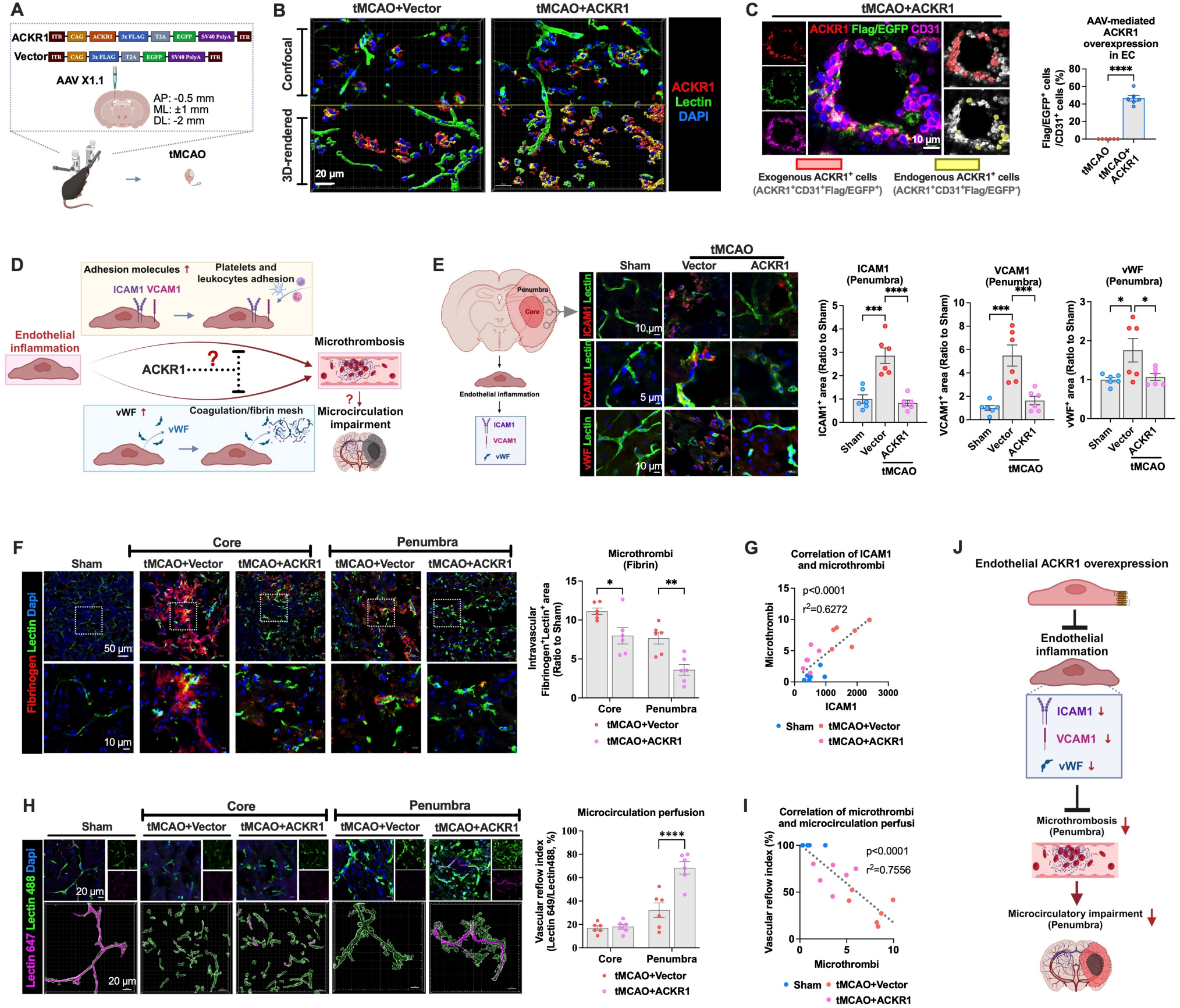
Endothelial ACKR1 overexpression suppresses endothelial inflammation and microthrombosis and improves microvascular reperfusion after tMCAO. (A) Schematic of stereotaxic intracerebroventricular delivery of AAV-X1.1 encoding ACKR1 or empty vector in 4-week-old mice. (B) Representative ACKR1/lectin immunofluorescence images in the ischemic hemisphere of AAV-Vector and AAV-ACKR1 mice at 1 day after tMCAO. (C) Triple immunofluorescence for ACKR1, Flag/EGFP, and CD31 at 3 days after tMCAO, with a schematic distinguishing exogenous and endogenous ACKR1 expression. Transduction efficiency was assessed by quantifying Flag/EGFP⁺CD31⁺ cells. (D) Schematic illustrating the contribution of endothelial adhesion molecules and vWF to microthrombosis. (E) Schematic of the analyzed penumbral region, representative ICAM1, VCAM1, and vWF immunofluorescence images, and quantification of marker-positive vascular area normalized to control in Sham, tMCAO+Vector, and tMCAO+ACKR1 mice at 1 day after surgery. (F) Representative fibrinogen/lectin immunofluorescence images and quantification of the microthrombi, normalized to Sham, in the ischemic core and penumbra of the same groups at 1 day after surgery. (G) Linear regression analysis between ICAM1 expression and the microthrombi across groups (r²=0.6272; P<0.0001). (H) Representative dual-lectin staining images and quantification of the vascular reflow index in the ischemic core and penumbra of Sham, tMCAO+Vector, and tMCAO+ACKR1 mice at 1 day after surgery. Lectin-647 labels reperfused vessels, and lectin-488 labels total vasculature. (I) Linear regression analysis between the microthrombi and vascular reflow index. (J) Proposed model in which endothelial ACKR1 overexpression reduces ICAM1, VCAM1, and vWF expression, limits penumbral microthrombosis, and alleviates microcirculatory impairment. Data are mean ± SD (n=6). Statistical analysis: one-way or two-way ANOVA, followed by Tukey’s multiple comparisons test. *P<0.05, **P<0.01, ***P<0.001, ****P<0.0001. Scale bars, 20 μm in B and H; 10 μm in C; 10 and 5 μm in E; 50 and 10 μm in F.

Endothelial inflammation plays a crucial upstream role in two prothrombotic processes, including the expression of adhesion molecules (ICAM-1, VCAM-1) that mediate platelet and immune cell adhesion^35,36^, as well as vWF release that promotes platelet adhesion/aggregation and fibrin mesh formation^37,38^ (Figure 3D). After stroke, ICAM-1, VCAM-1, and vWF were strongly induced in penumbral microvessels, whereas EC-specific ACKR1 overexpression markedly attenuated their induction (Figure 3E, S3A).

We further assessed the impact of ACKR1 overexpression on microthrombosis and microcirculatory perfusion. Fibrin(ogen) was barely detectable in sham mice but markedly increased in ischemic mice, presenting as both intravascular fibrin(ogen) (occlusive deposits within vessels, defined as microthrombi) and extravascular fibrin(ogen) deposition (leakage into the parenchyma), a well-documented feature of ischemic brain injury^39^. ACKR1 overexpression markedly reduced intravascular fibrin(ogen) deposition in both core and penumbra (Figure 3F). The penumbral microthrombi positively correlated with vascular ICAM-1 and VCAM-1 (but not vWF) expression (Figure 3G, S3B). We further evaluated immunothrombosis by co-labeling Ly6G, H3Cit, and Lectin. Unlike fibrin(ogen)-dominated microthrombi, we did not detect extensive immunothrombi formation 1 day post-ischemia, but abundant immunothrombi were detected by 3 days post-ischemia in AAV-Vector-treated mice, and this burden was markedly alleviated by ACKR1 overexpression (Figure S4).

Using dual-fluorescent Lectin labeling, we found that microvascular perfusion was severely impaired in both the ischemic core and penumbra after tMCAO in AAV-Vector-treated mice. By comparison, cerebral EC-specific ACKR1 overexpression significantly elevated the microvascular perfusion index and improved vessel integrity, with prominent improvement in the penumbra (Figure 3H, S5A). Furthermore, the microvascular reflow index is negatively correlated with microthrombi and pro-inflammatory endothelial molecules (Figure 3I, S3C). Functionally, the microthrombi index was negatively correlated with neurological function score, while the microvascular reflow index was positively correlated with neurological function (Figure 3H, S5B-C).

These findings indicate that endothelial-specific ACKR1 overexpression suppresses endothelial inflammatory activation and reduces the expression of adhesion molecules (ICAM1, VCAM1) and vWF, thereby mitigating microthrombus formation and improving penumbral microvascular perfusion after ischemic stroke (Figure 3J).

### ACKR1 enhances fibrinolysis by restoring tPA suppressed by endothelial inflammation

Beyond prothrombotic pathways, the endogenous fibrinolytic pathway is also regulated by endothelial inflammation. Tissue-type plasminogen activator (tPA) is a key thrombolytic factor that is commonly used for stroke thrombolysis^40^. ECs can produce tPA endogenously in response to stimuli^41,42^, but endothelial inflammation suppresses this production^43^, impairing both endogenous and therapeutic thrombolysis^44,45^ (Figure 4A). We found that tPA levels were higher in the ischemic hemisphere of AAV-ACKR1-treated mice, with no overt intracerebral hemorrhage (Figure 4B). To determine the location of tPA upregulation, we further performed immunofluorescence staining. The results showed that tPA levels were low in sham brains and only mildly elevated after tMCAO. Cerebral EC-specific ACKR1 overexpression markedly increased tPA levels in the ischemic penumbra (Figure 4C, S6A-B). This increase was negatively correlated with microthrombosis and robustly positively correlated with microcirculatory perfusion, suggesting that most of the variation in microcirculatory perfusion was associated with changes in tPA expression (Figure 4D).

**Figure 4.**
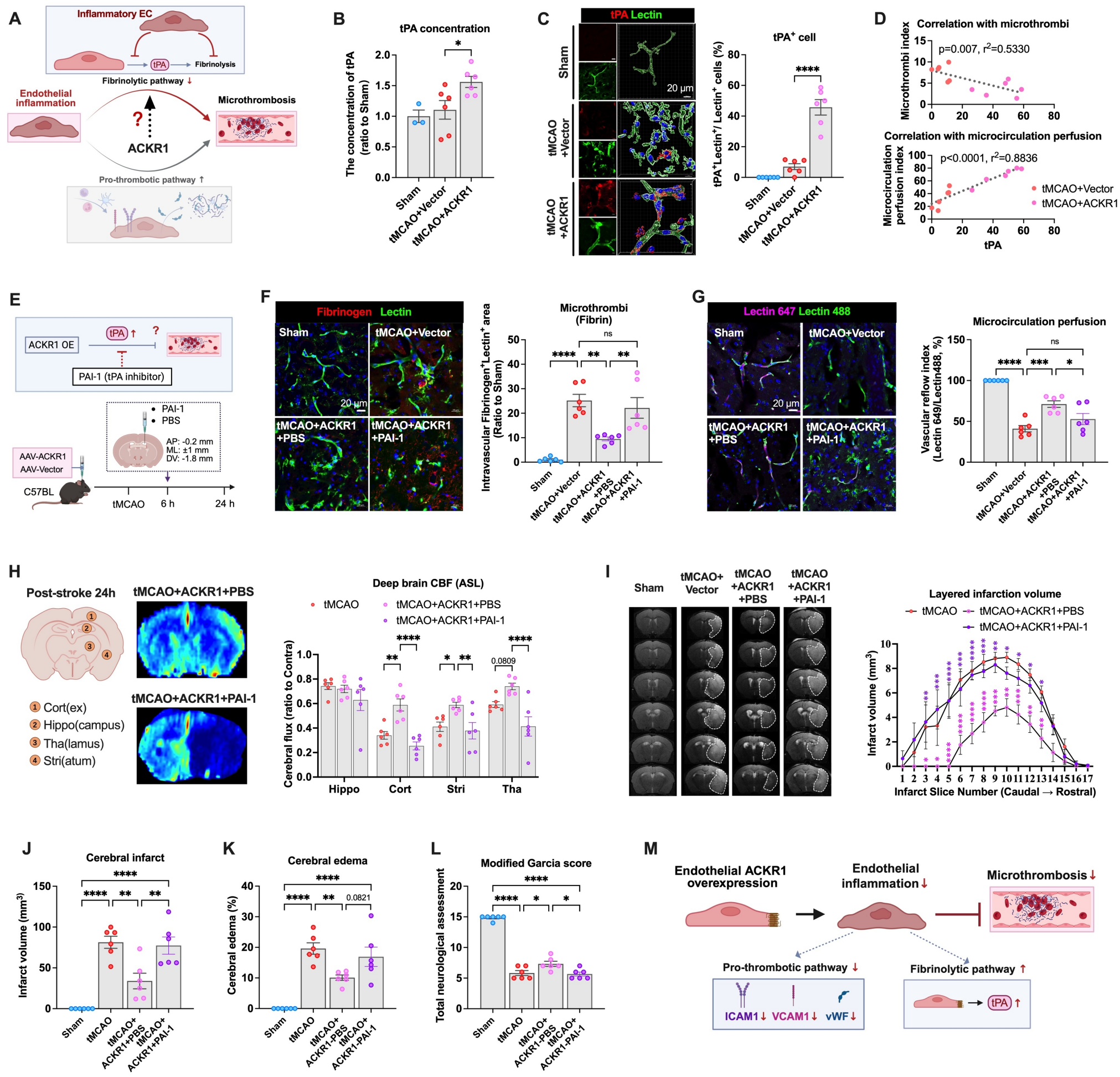
Endothelial ACKR1 overexpression restores tPA expression and promotes microvascular reperfusion after tMCAO. (A) Schematic illustrating the role of tPA in fibrinolysis and microthrombus clearance. (D) tPA protein levels in brain tissue homogenates measured by ELISA at 1 day after surgery. (C) Representative tPA/lectin immunofluorescence images and quantification of tPA⁺ endothelial cells in Sham, tMCAO+Vector, and tMCAO+ACKR1 mice at 1 day after surgery. (D) Linear regression analyses of tPA⁺ cells versus the microthrombus index and vascular reflow index. (E) Experimental design for intracerebroventricular administration of PAI-1 or PBS in AAV-ACKR1 mice after tMCAO. (F, G) Representative immunofluorescence images and quantification of the microthrombi (F) and vascular reflow index (G) in Sham, tMCAO+Vector, tMCAO+ACKR1+PBS, and tMCAO+ACKR1+PAI-1 groups at 1 day after surgery. (H) Regional cerebral blood flow in the hippocampus, cortex, striatum, and thalamus in the same groups at 1 day after surgery. (I–L) Representative T2-weighted MRI images and infarct volume distributions across slices (I), total infarct volume (J), cerebral edema (K), and neurological function scores (L) at 1 day after surgery. (M) Proposed model in which ACKR1 overexpression suppresses endothelial inflammation and restores tPA expression, jointly reducing microthrombosis. Data are mean ± SD (n=3–6). Statistical analysis: one-way or two-way ANOVA, followed by Tukey’s multiple comparisons test. *P<0.05, **P<0.01, ***P<0.001, ****P<0.0001. Scale bars, 20 μm in B, F, and G. PAI-1, plasminogen activator inhibitor-1; tMCAO, transient middle cerebral artery occlusion; tPA, tissue-type plasminogen activator.

To determine whether ACKR1-mediated thrombolysis depends on tPA signaling, we injected exogenous plasminogen activator inhibitor-1 (PAI-1), a tPA inhibitor, into AAV-ACKR1-treated mice at 6 h post-ischemia (Figure 4E). PAI-1 treatment mitigated the ACKR1-mediated reduction in microthrombi and improved microcirculatory perfusion (Figure 4F-G, S7A-B), suggesting that EC-specific ACKR1 enhances fibrinolysis by regulating tPA signaling. Functionally, ACKR1 overexpression enhanced CBF in multiple ischemic brain regions (Figure 4H), reduced infarct volumes (Figure 4I-J), decreased cerebral edema (Figure 4K), and improved neurological function (Figure 4L). Consistently, tPA levels were positively correlated with neurological function (Figure S6B). However, all these protective effects were abolished by PAI-1 (Figure 4H-L, supplemental Figure 7C–I).

In summary, endothelial ACKR1 plays a crucial role in suppressing endothelial inflammation, thereby alleviating microthrombosis. It functionally achieves this by decreasing adhesion molecules and vWF to dampen the prothrombotic pathway, while simultaneously activating the thrombolytic pathway by increasing tPA expression (Figure 4M).

### Endothelial-specific ACKR1 overexpression enhances penumbral blood flow and alleviates short- and long-term ischemic injury

To evaluate the overall effects of cerebral EC-specific ACKR1 overexpression on ischemic brain injury and functional outcomes, we systematically assessed CBF, brain infarct, and neurological function at 24 hours post-stroke (Figure 5A). Baseline CBF (Figure S8A) and behavioral performance (Figure S8B-E) were similar between groups before tMCAO. Body weight was comparable before surgery and showed similar reduction after ischemia in both groups (Figure S8F).

**Figure 5.**
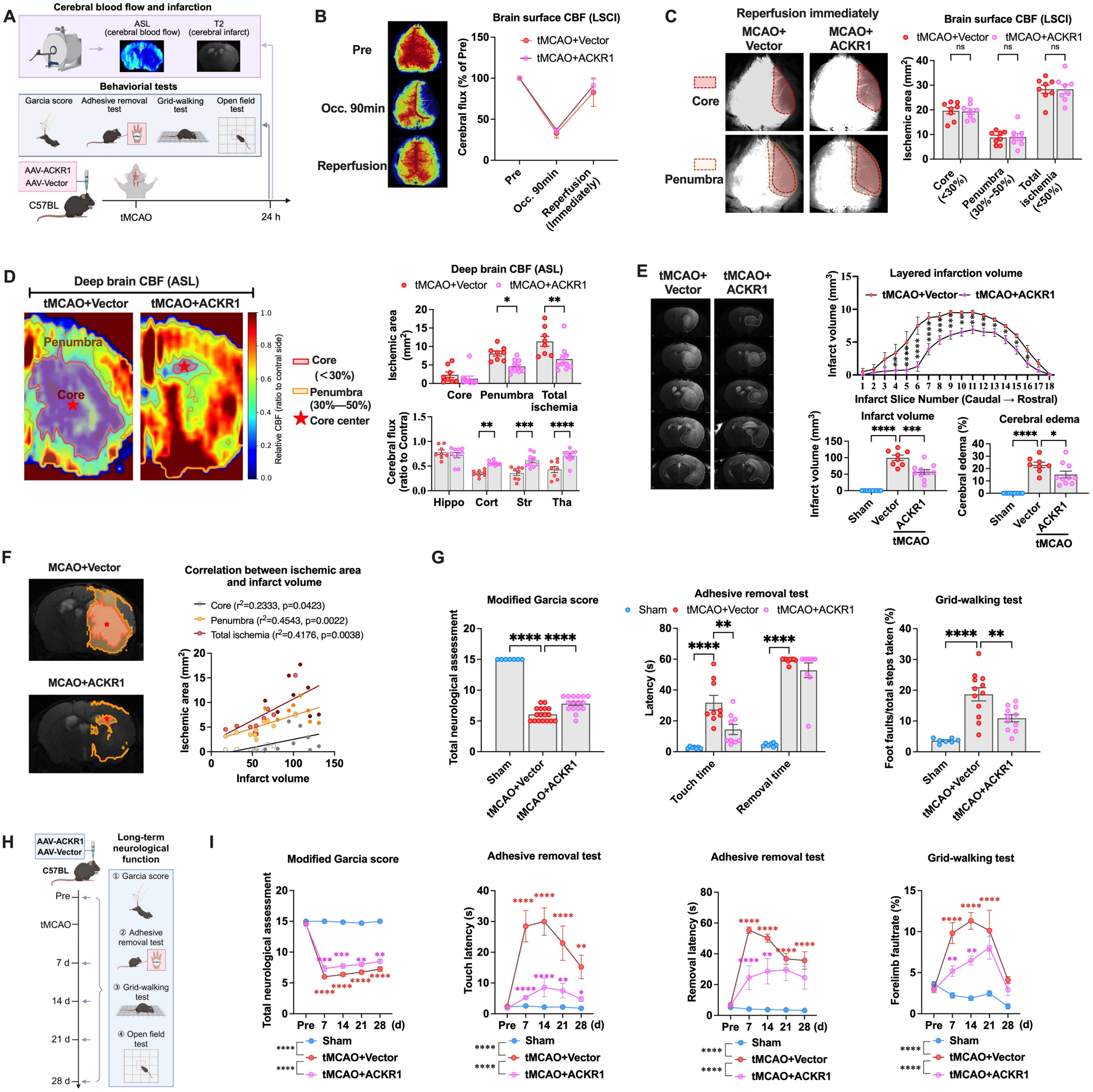
Endothelial ACKR1 overexpression improves cerebral perfusion and short- and long-term functional outcomes after tMCAO. (A) Experimental timeline for AAV-mediated ACKR1 overexpression, tMCAO, and cerebral perfusion and behavioral assessments at 24 h. (B) Representative laser speckle contrast imaging (LSCI) maps and relative cerebral blood flow during occlusion for model quality control in tMCAO+Vector and tMCAO+ACKR1 mice. (C) Cerebral blood flow–based delineation and quantification of the ischemic core (<30% of baseline) and penumbra (30– 50% of baseline) during occlusion. (D) Representative arterial spin labeling (ASL) perfusion maps at 24 h after reperfusion, distributions of relative cerebral blood flow (ipsilateral/contralateral ratio), quantification of core and penumbral areas, and regional cerebral blood flow in the hippocampus, cortex, striatum, and thalamus. Red asterisks indicate the ischemic core center. (E) Representative T2-weighted MRI images, infarct volume distributions across slices, total infarct volume, and cerebral edema at 24 h after reperfusion. (F) Overlays of ASL-defined ischemic regions and T2 lesions, with linear regression analyses between core, penumbral, or total ischemic area and infarct volume. (G) Behavioral assessments in Sham, tMCAO+Vector, and tMCAO+ACKR1 mice at 24 h: neurological function score, adhesive contact and removal latency, and forelimb fault rate in the grid-walking test. (H) Timeline for longitudinal behavioral assessments before surgery and on days 7, 14, 21, and 28 after tMCAO. (I) Longitudinal neurological function scores, adhesive contact and removal latencies, and forelimb fault rates in Sham, tMCAO+Vector, and tMCAO+ACKR1 mice. Data are mean ± SD (n=7 – 17). Statistical analysis: one-way or two-way ANOVA, followed by Tukey’s multiple comparisons test. *P<0.05, **P<0.01, ***P<0.001, ****P<0.0001. ASL, arterial spin labeling; LSCI, laser speckle contrast imaging; tMCAO, transient middle cerebral artery occlusion.

Dynamic brain surface CBF measured by laser speckle was comparable during ischemia and immediately after reperfusion in both groups (Figure 5B). Immediate post-reperfusion analysis verified similar ischemic areas, including the core and penumbra, confirming equivalent ischemic reperfusion injury in both groups (Figure 5C). Given that CBF assessment with laser speckle is limited to the cortical layer, we further used MRI ASL sequence to assess deep brain perfusion at 24 hours after ischemia. ACKR1 overexpression markedly reduced the total ischemic area and penumbral volume relative to the Vector group (Figure 5D). ACKR1 overexpression also significantly enhanced CBF in the cortex, striatum, and thalamus (Figure 5D). MRI T2 sequence showed that ACKR1 overexpression reduced both cerebral infarct volume and cerebral edema at 1 day after ischemia (Figure 5E). Increased CBF in the ischemic region, especially in the penumbra, was significantly correlated with reduced infarct volume (Figure 5F). Neurological assessments revealed significantly better function in the tMCAO+ACKR1 group. Mice with AAV-ACKR1 exhibited higher modified Garcia scores, shorter latencies to touch the sticker in the adhesive removal test, and fewer incorrect steps in the grid-walking test (Figure 5G). These results demonstrate that cerebral EC-specific ACKR1 overexpression enhances penumbral perfusion, thereby reducing ischemic brain injury and promoting neurological recovery in ischemic stroke mice.

Long-term prognosis is a core clinical endpoint for evaluating the effectiveness of stroke therapy. We thus explored whether cerebral EC-specific ACKR1 overexpression improves long-term outcomes in tMCAO mice, assessing sensorimotor and cognitive function at 7, 14, 21, and 28 days post-surgery (Figure 5H). tMCAO caused high mortality within 1 week, whereas ACKR1 overexpression reduced mortality (Figure S9A). The modified Garcia score indicated persistent neurological impairment in tMCAO mice, whereas ACKR1 overexpression markedly improved long-term neurological recovery (Figure 5I). The adhesive removal test revealed shorter latencies in ACKR1-overexpressing mice, reflecting improved long-term sensorimotor function (Figure 5I). The grid-walking test showed fewer foot faults, indicating improved functional outcomes (Figure 5I).

Cerebral ischemia also results in long-term cognitive impairment. We evaluated cognitive function at 28 days post-tMCAO using the novel object recognition test and the Y-maze test. In the novel object recognition test, tMCAO mice spent less time exploring the object and did so less frequently than sham mice, but ACKR1 overexpression significantly reversed this impairment (Figure S9B). Y-maze spontaneous alternation rate, an indicator of spatial working memory, was significantly lower in tMCAO mice, and ACKR1 overexpression restored this rate (Figure S9C). Additionally, EC-specific ACKR1 overexpression significantly reduced cerebral atrophy at 28 days post-stroke, indicating reduced long-term brain damage (Figure S9D).

In summary, cerebral EC-specific ACKR1 overexpression confers sustained neuroprotection, enhances long-term sensorimotor and cognitive function, and reduces cerebral atrophy after ischemic stroke, further supporting ACKR1 as a highly promising therapeutic target for ischemic stroke.

### Construction and screening for ACKR1-mimetic peptides antagonizing chemokine-induced endothelial inflammation

Building on our previous finding that ACKR1 is a promising therapeutic target for ischemic stroke, we sought to develop ACKR1-mimetic peptides that mimic ACKR1’s ability to inhibit chemokine-mediated inflammatory responses. ACKR1 interacts with multiple members of the CCL and CXCL families^19^ (Figure 6A). To identify key pro-inflammatory chemokines post-stroke, we analyzed chemokine expression in sham and tMCAO mice. Chemokine array and quantitative analysis revealed upregulation of multiple CCL (CCL2, 3, 4, 5, 12, 17) and CXCL (CXCL1, 2, 9, 10, 11, 13) family members in tMCAO mice (Figure S10A–B). qPCR confirmed CCL2 and CXCL2 as the most significantly upregulated chemokines post-ischemia (Figure S10C), and both can bind to ACKR1^19^.

**Figure 6.**
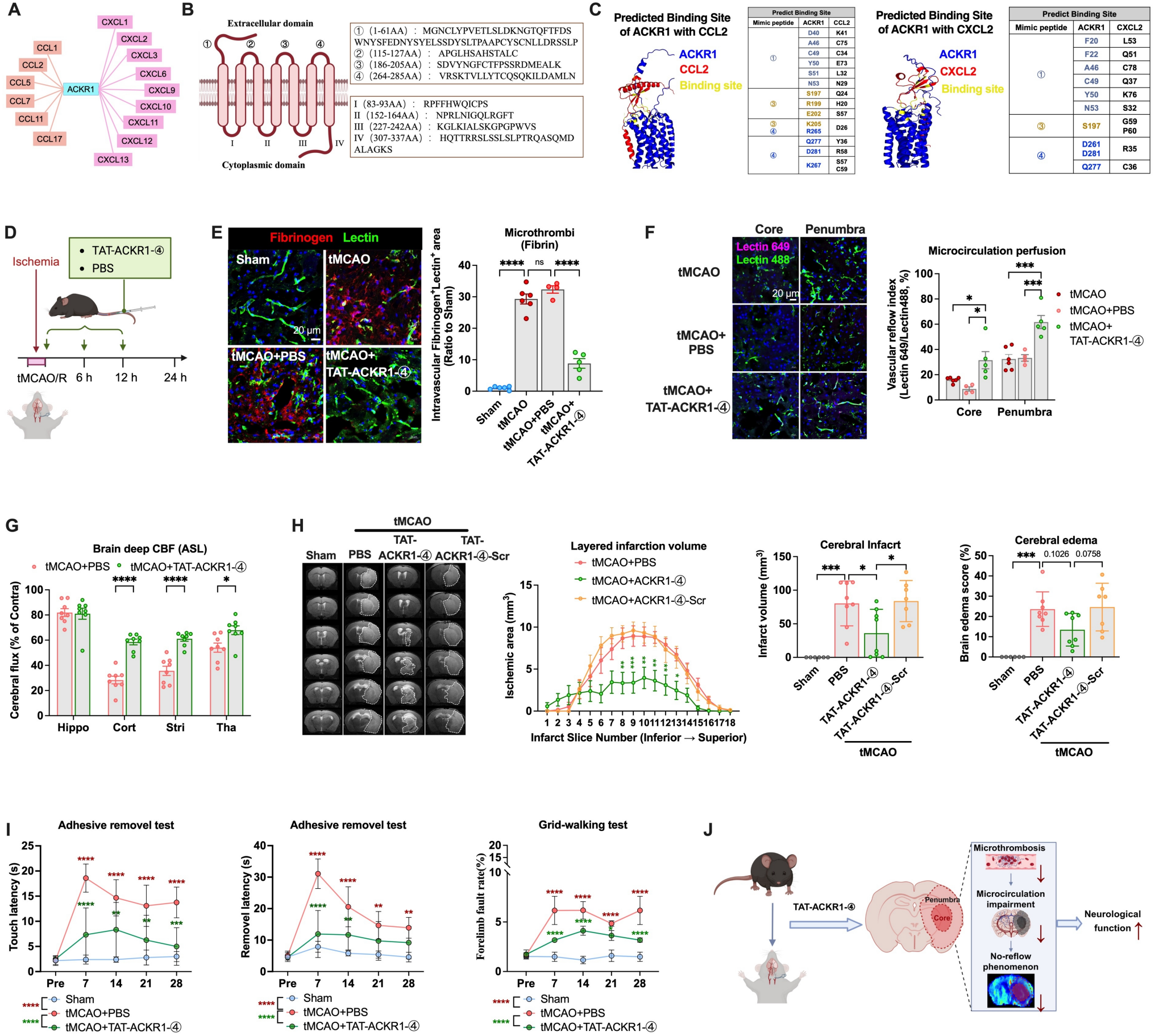
An ACKR1-mimetic peptide reduces microthrombosis and improves cerebral reperfusion and acute outcomes after tMCAO. (A) Schematic of ACKR1 interactions with CCL and CXCL chemokines. (B) Sequences of eight ACKR1-mimetic peptides derived from extracellular or intracellular domains. (C) AlphaFold3-predicted binding interfaces between ACKR1 and CCL2 or CXCL2, with interacting peptide regions and residues. (D) Treatment regimen showing intravenous administration of TAT-ACKR1-④ or PBS immediately and at 6 and 12 h after reperfusion. (E) Representative fibrinogen/lectin immunofluorescence images and quantification of the microthrombus index in Sham, tMCAO, tMCAO+PBS, and tMCAO+TAT-ACKR1-④ groups at 1 day after surgery. (F) Representative dual-lectin staining images and quantification of the vascular reflow index in the ischemic core and penumbra of the same groups at 1 day after surgery. (G) Regional cerebral blood flow assessed by arterial spin labeling (ASL) at 1 day after surgery. (H) Representative T2-weighted MRI images, infarct volume distributions across slices, total infarct volume, and cerebral edema at 1 day after surgery. (I) Neurological function score, adhesive removal test, and grid-walking test at pre-surgery and 7, 14, 21, and 28 days after surgery. (J) Schematic illustrating the proposed effects of TAT-ACKR1-④ in reducing penumbral microthrombosis, alleviating microcirculatory impairment and no-reflow, and improving neurological function after tMCAO. Data are mean ± SD (n=4–9). Statistical analysis: one-way or two-way ANOVA, followed by Tukey’s multiple comparisons test. *P<0.05, **P<0.01, ***P<0.001, ****P<0.0001. Scale bars, 20 μm in E and F. ASL, arterial spin labeling; tMCAO, transient middle cerebral artery occlusion.

We then designed ACKR1-mimetic peptides targeting the extracellular (①–④) and intracellular domains (I–IV) of the seven-transmembrane protein^46^ (Figure 6B). AlphaFold3 prediction identified extracellular sequences ①, ③, and ④ as capable of binding CCL2/CXCL2 (Figure 6C). Predicted binding sites between ACKR1 and other chemokines were also identified (Figure S11). We synthesized these candidate peptides and assessed their binding affinities to CCL2/CXCL2 via microscale thermophoresis (MST). ACKR1 sequence ① was discarded due to synthesis difficulties; peptide ④ exhibited the highest binding affinity to both CCL2/CXCL2 and was selected for further functional evaluation (Figure S12A).

Based on inflammatory cytokine expression and cell viability (Figure S13A–D), 200 ng/mL CCL2 and CXCL2 were used for in vitro experiments. CCL2/CXCL2 alone increased pro-inflammatory cytokines (IL-6, TNF-α, and IL-1β) and the anti-inflammatory factor IL-10 (a compensatory inflammatory response). Co-treatment with ACKR1-mimetic peptide ④ significantly reduced these chemokine-induced cytokine elevations in ECs, confirming its ability to inhibit chemokine-driven endothelial inflammation (Figure S12B–C).

These findings indicate that we successfully developed and tested an ACKR1-mimetic peptide ④ with high affinity for CCL2/CXCL2, which effectively blocked their pro-inflammatory effects on ECs.

### ACKR1-mimetic peptide reduces microthrombosis and promotes microvascular recanalization to mitigate ischemic injury

Building on *in vitro* evidence that ACKR1-mimetic peptide ④ counteracted CCL2/CXCL2-induced endothelial inflammation, we tested its therapeutic potential in tMCAO mice. To improve EC targeting, we conjugated the peptide to TAT (TAT-ACKR1④) for efficient EC delivery^47^. To confirm its cerebrovascular localization, we administered CY5-labeled TAT-ACKR1④ to sham and tMCAO mice. Immunofluorescence results confirmed peptide enrichment in cerebral microvessels (Figure S14A). We next evaluated the therapeutic efficacy of TAT-ACKR1④, which was administered via tail vein injection at 0, 6, and 12 h post-ischemia (Figure 6D). TAT-ACKR1④-treatment significantly reduced penumbral microthrombosis, mimicking the anti-microthrombotic effect of full-length ACKR1 overexpression (Figure 6E). It also improved cerebral microvascular perfusion (Figure 6F, S14B). ASL imaging confirmed that TAT-ACKR1④ restored CBF in multiple brain regions in tMCAO mice (Figure 6G). T2 imaging further showed smaller infarct volumes and less cerebral edema in TAT-ACKR1④-treated mice (Figure 6H). Garcia score, the adhesive removal test, and the grid-walking test revealed that TAT-ACKR1④ significantly improved long-term sensorimotor function and motor coordination (Figure 6I). Correlation analyses across groups validated the relationships among microthrombosis, microcirculatory reflow, cortical CBF, infarct volume, and neurological function (Figure S14C–I).

These in vivo results demonstrate that ACKR1-mimetic peptide ④ recapitulates the protective effects of full-length ACKR1 overexpression. Its delivery effectively reduces microthrombosis, promotes microvascular recanalization, restores CBF, and ultimately lessens ischemic brain injury, supporting this peptide as a promising candidate for ischemic stroke therapy.

## Discussion

In this study, we first delineate the temporal cascade and compositional features of post-reperfusion microthrombosis and identify endothelial inflammatory activation as an early upstream event in the occlusion of cerebral microvessels. Combining scRNA-seq, histological validation, endothelial-specific knockout and overexpression approaches, we clarify the protective role and underlying mechanism of cerebral EC-specific ACKR1 in ischemic stroke and demonstrate the therapeutic potential of a promising ACKR1-mimetic peptide. Mechanistically, cerebral endothelial ACKR1 directly responds to ischemia and bidirectionally regulates thrombotic balance by suppressing endothelial inflammation. Specifically, ACKR1 attenuates prothrombotic activity by downregulating adhesion molecules and vWF, while enhancing thrombolysis by restoring tPA levels. Collectively, these processes reduce microthrombosis and alleviate no-reflow, ultimately improving both acute and long-term stroke outcomes.

Clinically, approximately one-third of stroke patients derive no benefit^7^ from large-vessel recanalization mainly due to the no-reflow phenomenon^48^. This pathology is largely driven by the sequential cascade of endothelial activation, platelet adhesion, fibrin deposition, and subsequent immunothrombosis^11^, in which immunothrombi composed of platelets^49^, NETs, and fibrin exacerbate thromboinflammation and tissue damage^50–52^. Consistent with this, our temporal analysis reveals that platelet-fibrin microthrombi dominate the acute phase (within 24 h) after reperfusion, whereas neutrophil/NET-enriched microthrombi become prominent by day 3, indicating stage-specific composition of microvascular occlusion. We further demonstrate that endothelial inflammatory activation occurs as early as 3 h after reperfusion, preceding overt microthrombosis, which establishes endothelial inflammation as a key upstream event of immunothrombosis^53 39^. It drives microthrombus formation via both prothrombotic (upregulating adhesion molecules/vWF^35,36^) and antifibrinolytic (suppressing tPA^37,54^, enhancing PAI-1^55^) pathways^56^. Our genetic deletion of endothelial ACKR1 data show that endogenous endothelial ACKR1 constrains this pathological cascade. Furthermore, cerebral EC-specific ACKR1 overexpression effectively suppresses endothelial inflammation, reestablishes thrombotic balance, and promotes effective microcirculatory perfusion. It offers a more precise approach than thrombus-targeted therapies by addressing the root cause of microthrombosis without systemic immunosuppression.

ACKR1’s high chemokine-binding capacity and broad-spectrum affinity make it a key regulator of endothelial inflammation^57^, as it captures multiple stroke-related chemokines (e.g., CCL2, CXCL2) to block downstream inflammatory signaling and subsequent pathological processes^25^. This aligns with previous studies showing targeting endothelial inflammation (via Prx4^42^, Notch 1 inhibitors^43^, and Caveolin-1/RXR-γ axis activators^44^) improves stroke outcomes, confirming that focusing on key regulators of endothelial inflammation^58^, like ACKR1, represents a feasible therapeutic strategy for ischemic stroke.

Clinical translatability is critical for therapeutic strategy. Given persistent microcirculatory impairment limits large-vessel recanalization efficacy in many patients, we developed an ACKR1-mimetic peptide that recapitulated ACKR1’s chemokine-binding and anti-inflammatory activities. It can disrupt the endothelial inflammation-immunothrombosis cascade and address futile recanalization, highlighting its translational potential in ischemic stroke.

Despite promising findings, limitations remain: (1) the precise mechanism by which ACKR1 regulates chemokines (e.g., effects on EC/immune cell reprogramming^59–61^) requires further exploration; (2) findings were validated only in young C57BL/6 mice, whereas clinical stroke patients differ in gender^62^ and/or age^63^, which may influence the efficacy of ACKR1; (3) microthrombosis can be influenced by factors like circadian rhythms^48^ and stroke stage, which need consideration in future preclinical testing.

In conclusion, while large-vessel recanalization has markedly improved stroke outcomes^64^, microcirculatory impairment remains an unmet clinical need. Our findings highlight endothelial inflammation as a key target to improve microcirculatory perfusion, complementing existing recanalization therapies. By interrupting the endothelial inflammation-immunothrombosis cascade, these strategies may convert futile recanalization into effective microcirculatory perfusion, addressing the no-reflow phenomenon in ischemic stroke.

## Acknowledgements

This study was supported by the National Natural Science Foundation of China (Grant number: 82571493), Outstanding Youth Project of Capital Medical University (Grant number: B2403), National Scientific and Technological Innovation 2030 of China-Major project (2023ZD0505300, 2023ZD0505304). We thank BioRender (https://biorender.com) for providing the platform used to create the schematic diagrams in the manuscript.

## Authorship Contributions

Contribution: M. Guo, H. Fang, and S. Tang performed research, analyzed data, and wrote the manuscript. H. Chen, Z. Tian, W. Liu, Y. Li, Y. Lyu, Z. Li, Y. Gu, and R. Du performed research and analyzed data. Q. Shao, Z. Xu, F. Jin, X. Ge, and X. Guo provided intellectual input. X. Ji and J. Liu conceived and designed the study and wrote the manuscript. All authors read and revised the manuscript.

## Data Sharing Statement

All data supporting the findings of this study are available within the paper and its Supplementary Information files. Materials generated in this study are available from the corresponding author upon reasonable request. For original data, please contact.

